# Regeneration of genome- and prime-edited shoots from apple protoplasts

**DOI:** 10.64898/2026.12.21.774755

**Authors:** Xavier Gaudet, Emilie Vergne, Benoit Danilo, Aurélie Quillien, Bruno Studer, Giovanni A. L. Broggini

## Abstract

In vegetatively propagated crops such as apple (*Malus × domestica* Borkh.), genome editing is largely restricted to transgenic approaches. This is because alternative approaches relying on transient methods require the regeneration of shoots from single edited protoplasts. Shoot regeneration from protoplasts has rarely been achieved in apple and has never been successfully performed from ribonucleoprotein (RNP)-transfected apple protoplasts. Here, a shoot regeneration protocol from suspension culture-derived single cells relying on nurse cultures and the peptide growth factor phytosulfokine-*α* (PSK-*α*) was established and successfully applied to protoplasts isolated from the three apple cultivars ‘Gala Galaxy’, ‘Golden Delicious’ and ‘Granny Smith’. Both PSK-*α* and nurse cultures induced callus formation from protoplasts, although this was strongly genotype-dependent, and enabled subsequent shoot regeneration. Transfections with RNPs targeting the apple fire blight susceptibility gene *DIPM4* and the positive regulator gene for stomatal development *STOMAGEN* produced editing frequencies up to 40.9% among regenerated shoots. Overall, 16 lines with *DIPM4* edits and four lines with *STOMAGEN* edits were recovered. Additionally, using transient plasmid delivery to protoplasts, we achieved prime editing in apple by editing the acetolactate synthase (*ALS*) gene to confer chlorsulfuron resistance. Under chlorsulfuron selection, one out of 107 protoplast-derived calli survived and was successfully regenerated into a shoot carrying one copy of the allele with the intended missense and silent substitutions. To our knowledge, these are the first genome- and prime-edited apple shoots regenerated from transiently transfected protoplasts.

## Introduction

Genome editing is an effective tool for crop improvement. However, in vegetatively propagated species that are recalcitrant to tissue culture, its application is often restricted to transgenic approaches. Transient strategies that don’t rely on genomic integration of recombinant DNA, mainly polyethylene glycol (PEG)-mediated transfection of protoplasts with ribonucleoprotein complexes (RNPs; Woo et al., 2015) or plasmids, have therefore been developed. However, these strategies are dependent on the regeneration of shoots from single edited protoplasts to ensure uniform genotypes. In apple, this remains a difficult task, as the few regeneration protocols that have been published are notoriously difficult to replicate, and hence they need optimization. The incorporation of the peptide growth factor phytosulfokine-*α* (PSK-*α*) and nurse cultures into the culture medium enabled efficient shoot regeneration from suspension-derived single cells in apple (Gaudet et al., 2026). Transferring this strategy to apple protoplasts might enable shoot regeneration, thereby paving the way for recovering edited shoots following transient RNP delivery. It could also be combined with plasmid-based prime editing (Anzalone et al., 2019), which does not rely on non-homologous end joining, instead allows template-guided edits, such as specific aminoacids substitutions or modification of promoter sequences to alter expression. Here, we aimed to establish a robust workflow for shoot regeneration from apple protoplasts and combine this with transient gene editing approaches.

## Results and Discussion

Protoplasts were isolated in four separate experiments from *in vitro* leaves of ’Gala Galaxy’, ’Golden Delicious’ and ’Granny Smith’ and assessed for yield, viability and share of cells showing partial cell wall digestion. Yields, expressed as protoplasts g^−1^ fresh weight, ranged between 6 *×* 10^4^ and 7.34 *×* 10^6^ with a median of 3.46 *×* 10^6^. The yield and share of partially digested cells varied with genotype and preparation across independent isolations, whereas the viability stayed consistently above 89 % (Table S1). Freshly isolated protoplasts were embedded and cultured in a two-fold factorial design, investigating the supplementation of 100 nM PSK-*α* and the incorporation of nurse cultures. Both treatments, alone or in combination, allowed protoplast-to-shoot regeneration within seven months (Figure 1a) in all cultivars tested, while their omission completely suppressed callus formation, a prerequisite for shoot formation (Table S1). For ’Golden Delicious’ and ’Granny Smith’, the highest callus yield per 5 *×* 10^4^ embedded protoplasts was 58 and two, respectively. ’Gala Galaxy’ exhibited the highest efficacy in callus formation per 5 *×* 10^4^ embedded protoplasts with an average of 220 calli by incorporating nurse cultures, 361 by supplementing PSK-*α* and 450 when combined (Figure 1b). A correlation between callus formation and the share of partially digested cells was identified and confirmed with additional experiments (Figure S1). The meristem induction efficiency was not significantly impacted by the calli pretreatment and showed high variability, even within technical replicates (Figure S2; Table S1). ’Gala Galaxy’, displaying the most reliable protoplast-to-shoot regeneration compared to ’Golden Delicious’ and ’Granny Smith’, was chosen for the following gene editing experiments.

**Figure 1:**
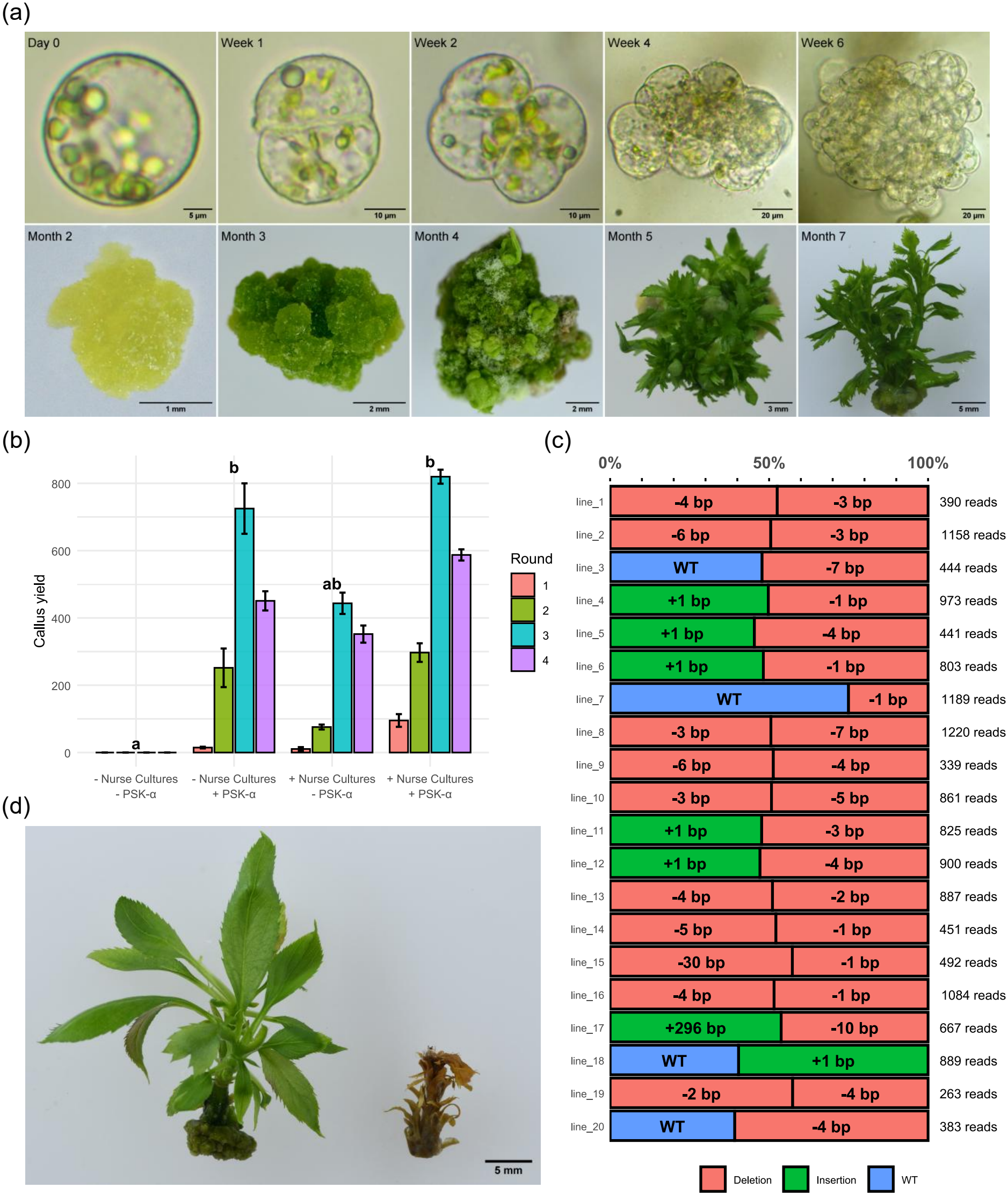
Shoot regeneration from genome- and prime edited apple protoplasts. (a) Morphological progression from apple protoplasts to shoots, with time and size scale indications. (b) Callus yield, measured per 50,000 embedded protoplasts across different treatments in apple cultivar ’Gala Galaxy’. Bars represent the mean callus count ± standard deviation of four alginate disks per experimental repetition. The lowercase letters indicate statistically significant differences between treatments (*p <* 0.05, determined by Šidák-adjusted pairwise comparisons following a two-way randomized block ANOVA). (c) Visualization of the proportions and depth of the long-read sequencing data derived from edited ’Gala Galaxy’ lines. The gene *DIPM4* was targeted in line 1-16 while the gene *STOMAGEN* was targeted in line 17-20. (d) Comparison of an acetolactate synthase (*ALS*) prime edited (left) and a wild-type (right) ’Gala Galaxy’ shoot after two months on medium containing 300 nM chlorsulfuron.

Protoplasts of the cultivar ’Gala Galaxy’ were transfected with RNPs using separate sgRNAs targeting either *DIPM4* (Malnoy et al., 2016) to reduce fire blight susceptibility or *STOMAGEN* (Zuffa et al., 2026) to reduce stomatal density, which putatively improves water use efficiency. Editing efficiencies of the RNP-transfected protoplast populations were evaluated by short-reads (Illumina) amplicon sequencing, and in three cases a subset of the protoplast population was cultivated for shoot regeneration, which generated a total of 121 shoots (Table S2). At the shoot level, the two transfections targeting *DIPM4* yielded editing efficiencies of 40.9% and 27.3%, resulting in a total of 16 edited shoots out of 44 analyzed (Figure 1c; Table S2). When targeting *STOMAGEN*, an editing efficiency of 17.7% was achieved, with four shoots carrying edits out of 17 analyzed. Out of the 20 lines harboring edits, 16 display biallelic edits, including nine lines where the biallelic mutations result in a frameshift (Figure 1c; Figure S3; Figure S4).

Eventually, plasmid-based prime editing was established in ’Gala Galaxy’ protoplasts using the plasmid 2_TYPEX_76_NptII_ePPe_ALSPommier (Figure S5). Solely as a proof of concept, and not as an agronomic trait, this plasmid carries a pegRNA targeting the acetolactate synthase (*ALS*) to introduce a chlorsulfuron-resistant allele (Figure S6), an outcome previously attempted by base editing in apple (Malabarba et al., 2021). Following plasmid transfection and protoplast to callus regeneration, a total of 107 calli underwent chlorsulfuron selection, and a single resistant callus survived and developed into a shoot. Molecular characterization confirmed the presence of one resistance allele corresponding to the pegRNA-provided template and its activity was demonstrated on medium containing 300 nM chlorsulfuron (Figure 1d).

In conclusion, we established a protoplast-to-shoot regeneration protocol for apple by combining PSK-*α* supplementation with the incorporation of nurse cultures. We validated the applicability of this protocol for RNP-mediated genome editing and transient plasmid-based prime editing, by generating, a first set of RNP- or prime-edited apple shoots that are regenerated from protoplasts. The strong genotype effect shows that cultivar-specific optimization will still be needed. Even so, the workflow opens the way to precise, integration-free gene editing in apple, in line with emerging NGT frameworks.

## Author contributions

- X.G.: Experimental design, protocol establishment, experiments, data analysis.
- E.V., B.D., A.Q.: Prime editing construct design and cloning.
- G.B.: Experimental design and project supervision.
- B.S.: Funding acquisition and project guidance.
- All authors: Interpretation of results and manuscript writing.

## Acknowledgements

We thank Dr. Mickael Malnoy (FEM, Italy) for providing the *in vitro* lines ‘Golden Delicious’ and ’Gala Galaxy’, Jonathan Ohnmacht for providing the *in vitro* line ‘Granny Smith’ as well as the *STOMAGEN* sgRNA sequence and primers, and Kevin Kaufmann for for helpful discussions and for providing the *ALS* primers.

## Data availability

Long-read sequencing data generated in this study are available from the corresponding author upon reasonable request.

## Supporting Information

Additional supporting information is provided in the Supplementary Methods and Figures section (Figure S1-S6) and the Supplementary Tables (Table S1-S4).

## Supplementary Methods and Figures

### Plant material

Three apple cultivars, ’Gala Galaxy’, ‘Golden Delicious’ and ‘Granny Smith’, were maintained in tissue culture as shoot tip clones according to Gaudet (et al., 2026). The shoots were grown at 22–25 °C under 16 h photoperiod.

### Protoplast isolation

Protoplasts were isolated from *in vitro* propagated shoots that were 5 weeks old. The shoot tips and leaves were cut into 1 mm slices and incubated in enzyme solution (Table S3) for 16 h in the dark at room temperature (RT) on an orbital shaker at 50 rpm. The released protoplasts were filtered, using a 40 µm cell strainer (Corning, #CLS431750, Merck) and washed with WI buffer (Table S3). Washed protoplasts were resuspended in 2 mL WI and overlayed onto a 21% sucrose cushion for floatation centrifugation. Viable protoplasts settled at the interface and were extracted with a Pasteur pipette. The isolated protoplasts were washed with WI before resuspending them in WI for direct regeneration or in MMG buffer (Table S3) for transfections. The protoplast yield was assessed on a microscope using a Neubauer chamber. All centrifugation steps were carried out at 100 *× g* for four minutes with slow deceleration.

### Viability assay

Protoplast viability was evaluated by fluorescein diacetate (FDA, #F1303, Thermo Fisher Scientific) staining. The FDA working solution was prepared by adding 10 µL FDA stock (5 mg/mL acetone) to 490 µl of WI buffer. The protoplasts were stained by mixing protoplasts in a 2:1 ratio with the working solution and incubating them 5 min in the dark, before assessing viability using a fluorescence microscope.

### Assessment of cell wall digestion

Incomplete cell wall digestion, seen as cells that were not perfectly spherical, were assessed visually or by staining of the cell wall, using Calcofluor White Stain (#18909, Sigma-Aldrich; 5 µl stock solution/30 µl protoplasts). The cells were examined with a fluorescence microscope.

### Protoplast regeneration

The protoplast density was adjusted to 400 protoplasts/µL and mixed with the same volume of alginate solution (1.6% Na-alginate, 0.5 M mannitol, pH 5.8). The mixture was casted as 250 µL disks (200 protoplasts/µL) on calcium agar plates (50 mM CaCl_2_, 0.4 M mannitol, 1.4% plant agar, pH 5.8). Solidified disks were cultured in liquid regeneration medium, adapted from (Gaudet et al., 2026) by including 250 mg/L cefotaxime, 0.4 M mannitol and increasing the *α*-Naphtalene acetic acid (NAA) concentration to 2.6 µM. The protoplast samples were incubated in the dark at 22-25°C. The medium was renewed every 7-10 days with a reduced mannitol content in the following sequence: twice with 0.2 M, once with 0.1 M and finally the mannitol was completely removed from the medium. Callus release, meristem induction and shoot elongation was performed according to Gaudet (et al., 2026).

### Nurse cultures

Nurse cultures were co-cultured with the embedded protoplasts in form of a 500 µL disk (250 suspension culture-derived single cells/µL) of proliferating cells. The nurse disks were casted one week prior to the protoplast isolation to provide the protoplasts with actively dividing nurse cells. The suspension culture initiation, maintenance, single cell harvest and embedding was done according to Gaudet (et al., 2026). To avoid nurse cell contamination of the protoplast sample, the nurse cells were embedded in alginate disks and were removed from the petri dish as soon as the first nursing calli started to detach from the disk (after 6-8 weeks).

### Callus yield and meristem induction efficiency

The callus yield per protoplast disk was quantified using a stereo microscope one week after callus release. Meristem growth was assessed using a stereo microscope three months after callus release. Meristem induction efficiency was calculated as percentage of calli containing at least one meristem relative to the total number of available calli.

### Prime editing plasmid construction

Plasmid backbone and regulatory elements were chosen according to (Charrier et al., 2019; Bodelot et al., 2025). The prime editor ePPE encodes a nickase Cas9 (H840A) derived from the native *Cas9* gene of *Streptococcus pyogenes* fused to a reverse transcriptase from the Moloney murine leukemia virus (MMLV) with point mutations (D200N, T306K, W313F and T330P) and an RNAse H domain removed, and a nucleocapsid sequence between the *Cas9* and the reverse transcriptase (Zong et al., 2022). SV40-NLS were added at the N and C terminal part of the protein complex. This fusion gene is driven by a PcUbi4-2 promoter (P) from parsley (*Petroselinum crispum*) and transcription is terminated by the Pea3a terminator (T) from pea (*Pisum sativum*). The 20 bp gRNA to target the *ALS* gene was chosen using the CRISPOR-tefor website (https://crispor.gi.ucsc.edu/crispor.py) by choosing the best gRNA at the desired target (Haeussler et al., 2016). The reverse transcriptase (RT) template encodes three nucleotide substitutions: one missense mutation conferring chlorsulfuron resistance (CCC→TCC; P185S) in the *ALS* gene, which serves as a selectable edit, and two synonymous substitutions, one of which disrupts the protospacer adjacent motif (PAM) to prevent re-cleavage of the edited allele. The pegRNA was placed under the control of the *Malus domestica* U6 promoter (MdU6; Charrier et al., 2019), and a structured evopreQ1 RNA motif was appended to its 3’ end to protect it from exonucleolytic degradation. All elements were assembled by Golden Gate cloning.

### Ribonucleoprotein (RNP) and plasmid transfection

RNPs were formed by combining the desired amount of Cas9 (Integrated DNA Technologies IDT, Coralville, IA, USA) and sgRNA (IDT) with Nuclease-Free Duplex Buffer (IDT) in a 2 mL tube and incubating 10 min at RT before freezing them at −20 ^°^C (used within 3 weeks; Table S2; Table S4). For the plasmid transfection, a 2 mL tube with 12.5 µg prime editing plasmid (2_TYPEX_76_NptII_ePPe_ALSPommier; Figure S5) was prepared. The density of freshly isolated protoplasts was adjusted to 1000 protoplasts/µL with MMG buffer and 200 µL (2 *×* 10^5^ protoplasts) was added to the tubes with the assembled RNPs or plasmid. Then, the same volume of PEG buffer (Table S3) was added and the protoplasts were mixed gently but quickly. The mixture was incubated 30 min in the dark at RT on an orbital shaker at 40 rpm. To stop the reaction, 950 µL W5 buffer (Table S3) was added to the tube, mixed by inversion and incubated 10 min at RT. The protoplasts were subsequently washed in 1 mL W5 and incubated for another 5 min at RT. After incubation, the protoplasts were washed twice with 1.5 mL WI and resuspended in 0.5 mL WI. An aliquot of 125 µL (5 *×* 10^4^ protoplasts) was transferred to a 1.5 mL tube and incubated for 72 h at 27 ^°^C before removing the supernatant and freezing the pellet at −20 ^°^C. The remaining protoplasts were embedded, cultured and regenerated as described above. All centrifugation steps were carried out at 100 *× g* for four minutes with slow deceleration.

### Chlorsulfuron selection

Calli originating from the prime editing plasmid transfection were transferred to selective medium containing 2 nM chlorsulfuron (Table S3). The medium was renewed every two weeks to provide reliable selection. After six weeks on selection medium, the surviving callus was transferred to medium lacking chlorsulfuron to complete the regeneration as described above.

### Short-read amplicon sequencing

Protoplast pellets were thawed and resuspended in 60 µL water. RNase A and Proteinase K treatment was performed before boiling them at 95 ^°^C for 20 min. The KAPA3G Plant PCR Kit (Roche, Basel, Switzerland) was used for a 40 cycle amplification of the target sequence using 10 µL template and primers with Illumina Nextera adapter overhangs (Table S4). Three PCR reactions were carried out per sample and then combined for purification using the QIAquick PCR Purification Kit (Qiagen, Hilden, Germany). The purified fragments were sent to Microsynth (Balgach, Switzerland) for second-step PCR and amplicon deep sequencing. The sequencing data was analyzed using the CRISPRnano web server (Nguyen et al., 2022).

### Long-read amplicon sequencing

Leaf samples of regenerated shoots were lyophilized before disrupting the tissue via bead beating. Genomic DNA was isolated using the DNeasy Plant Mini Kit (Qiagen, Hilden, Germany).

Amplification of the target region was performed with specific primers (Table S4) in a 35 cycle PCR using the Q5 High-Fidelity DNA Polymerase (New England Biolabs, Ipswich, MA, USA) and 30 ng genomic DNA (10-30 ng/µL) as template. The PCR cleanup was conducted as described above. The purified samples were sequenced by Microsynth AG (Balgach, Switzerland) using the Oxford Nanopore Technologies (ONT, Oxford, UK) platform. Sequencing data was analyzed as described above. The alignment of the edited alleles was visualized using Benchling (https://benchling.com).

## Data analysis and visualization

Data was analyzed and visualized using R version 4.5.0 (R Core Team, 2025). Minor adjustments (brightness and contrast) and the addition of scale bars to the photographs were done using Fiji 2 (Schindelin et al., 2012).

---

**Figure S1:**
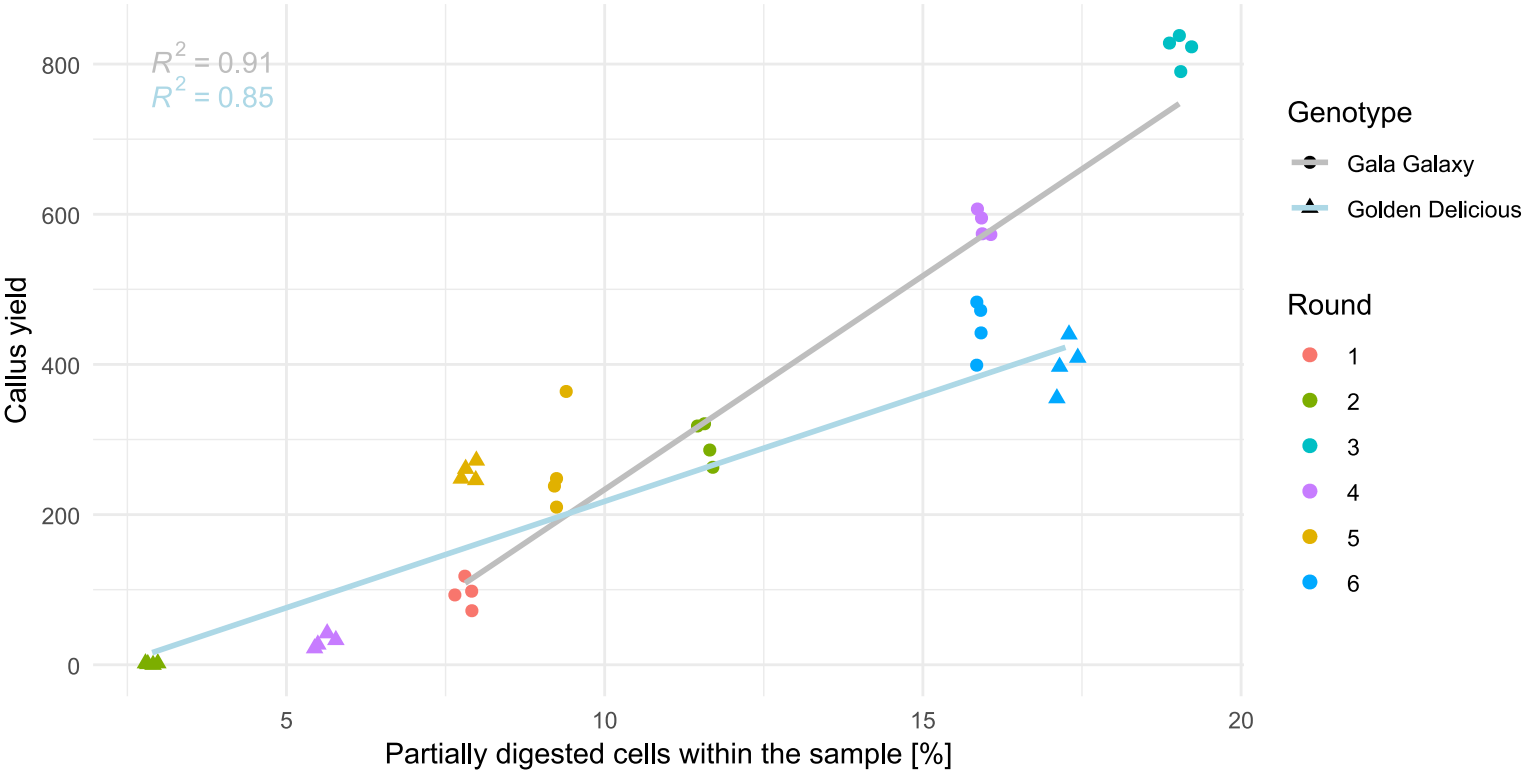
Correlation of the callus yield and the share of partially digested cells within the samples. The callus yield was measured per 50,000 embedded protoplasts after culturing them in medium supplemented with PSK-*α* and nurse cultures. The genotype-specific linear regression lines are shown including their respective *R*^2^.

**Figure S2:**
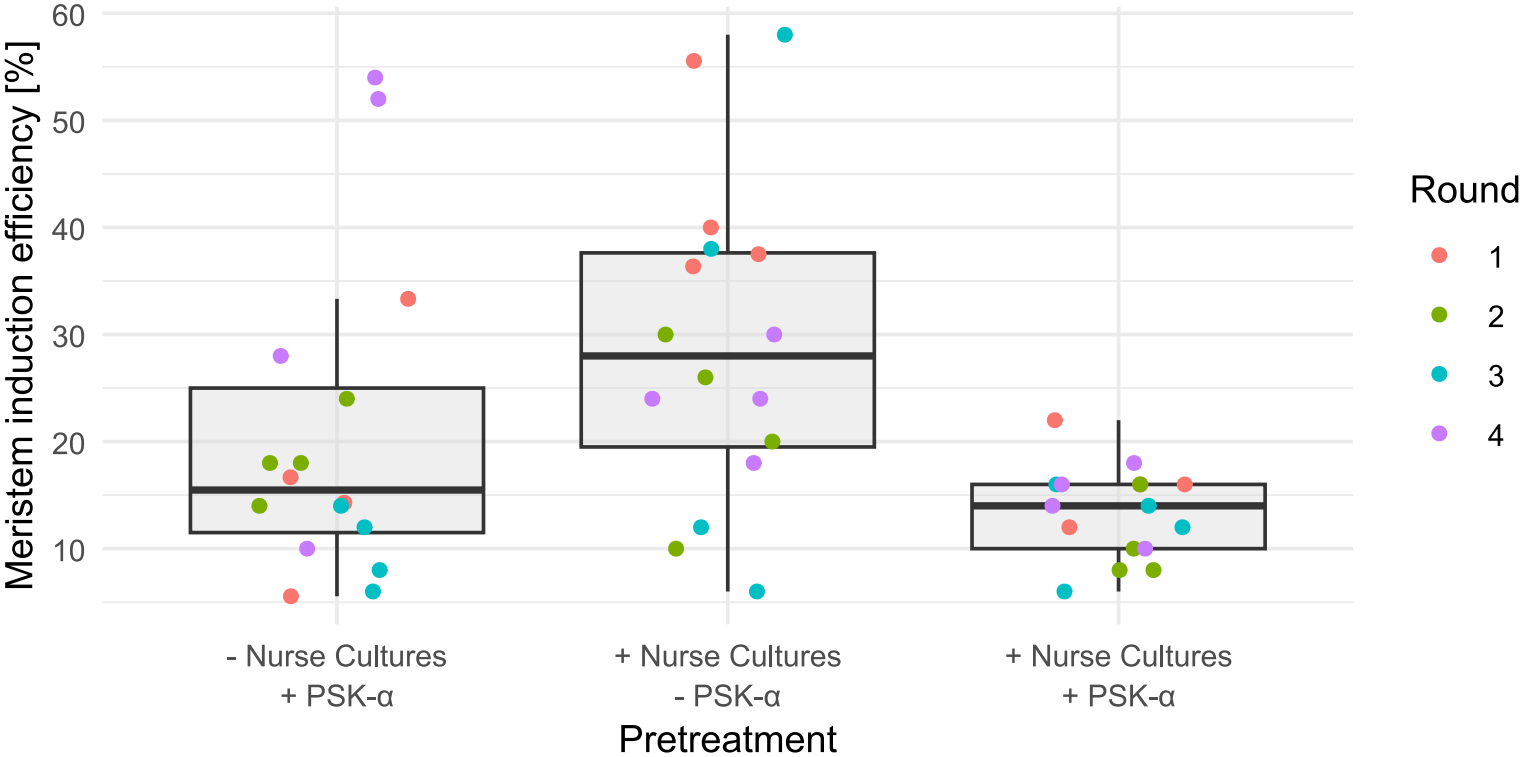
Meristem induction efficiency following different pretreatment conditions of the apple cultivar ’Gala Galaxy’. Boxplots show the distribution of meristem induction efficiency across four independent experimental rounds for each pretreatment.

**Figure S3:**
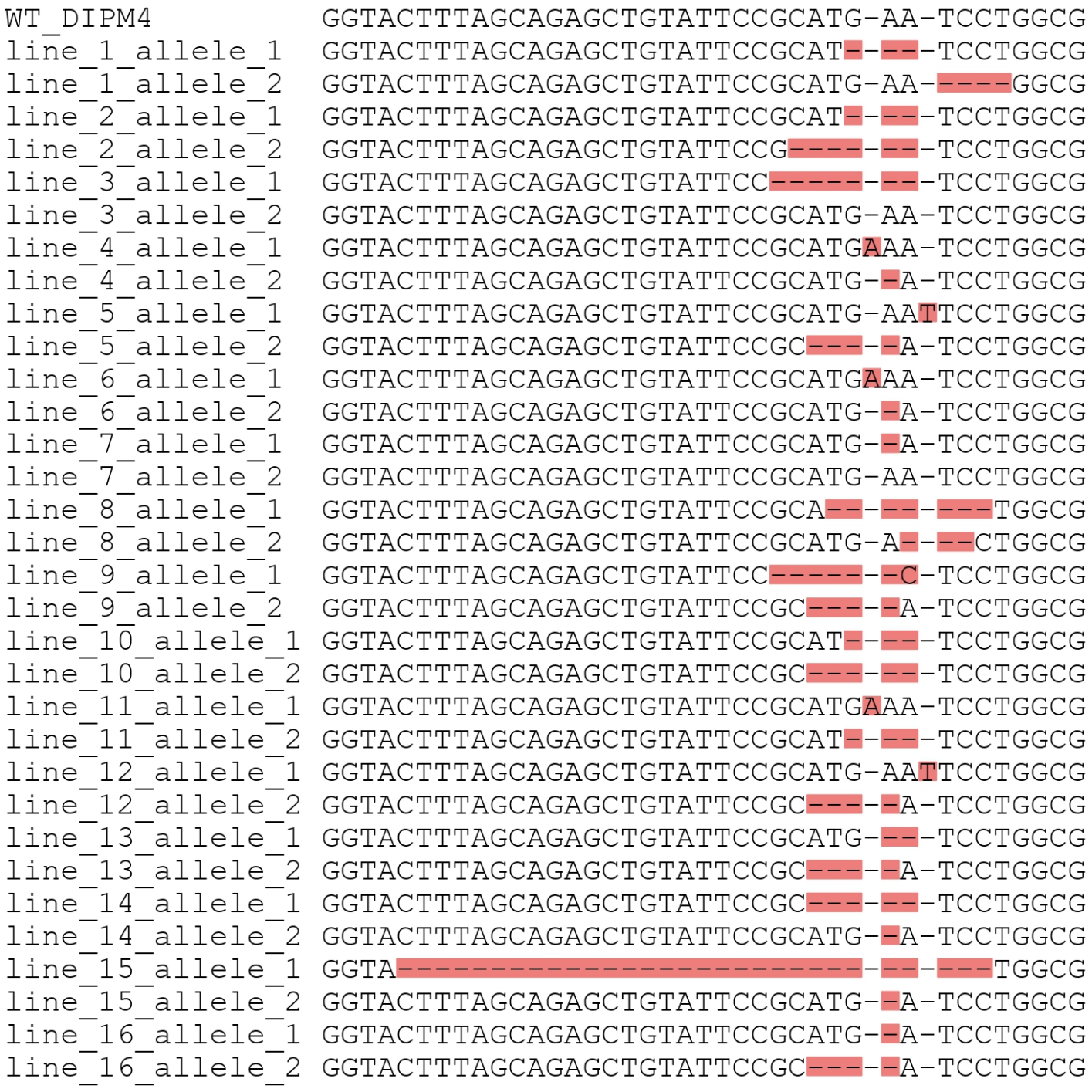
DNA sequence alignment of the *DIPM4* edited lines.

**Figure S4:**
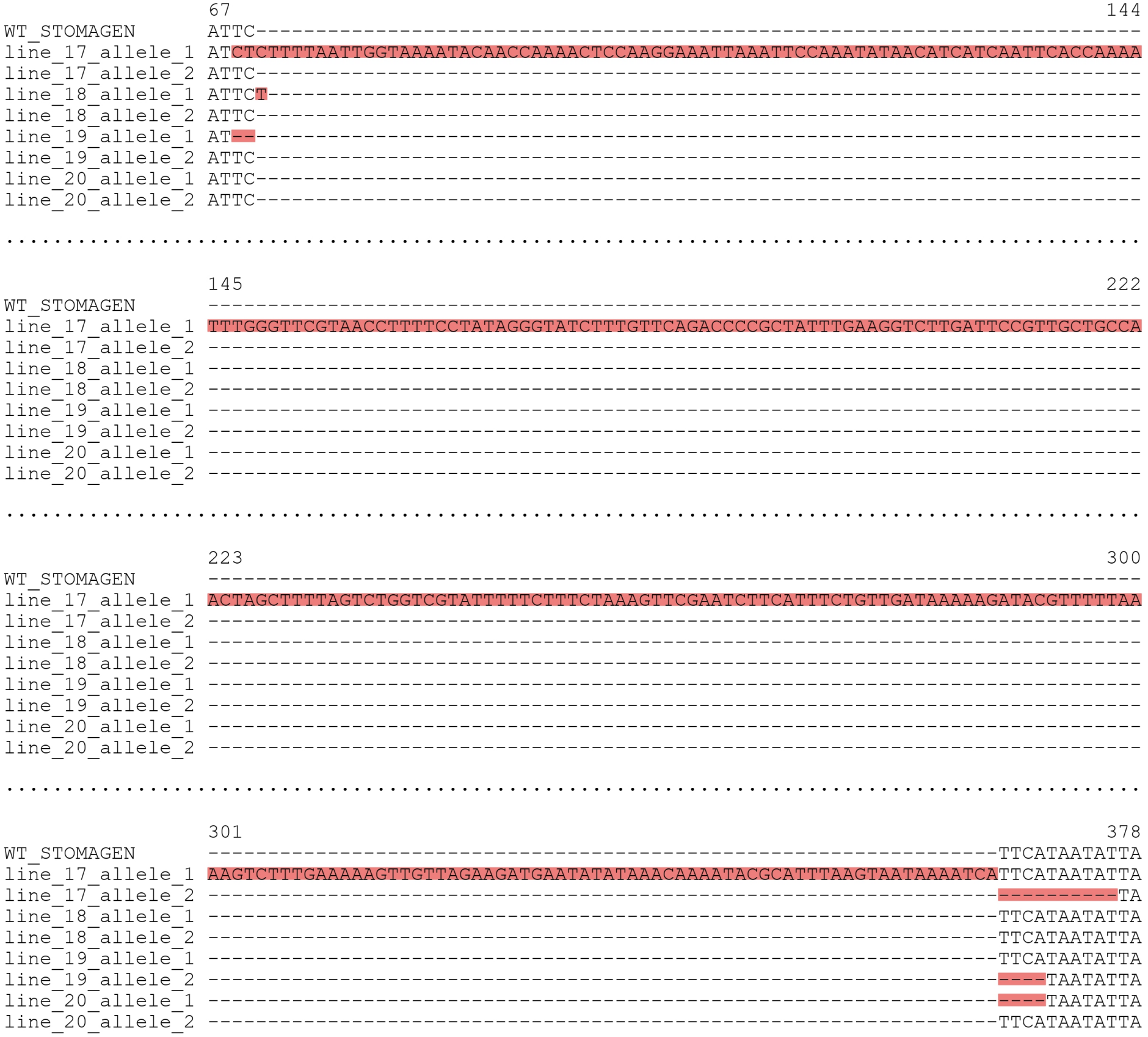
DNA sequence alignment of the *STOMAGEN* edited lines.

**Figure S5:**
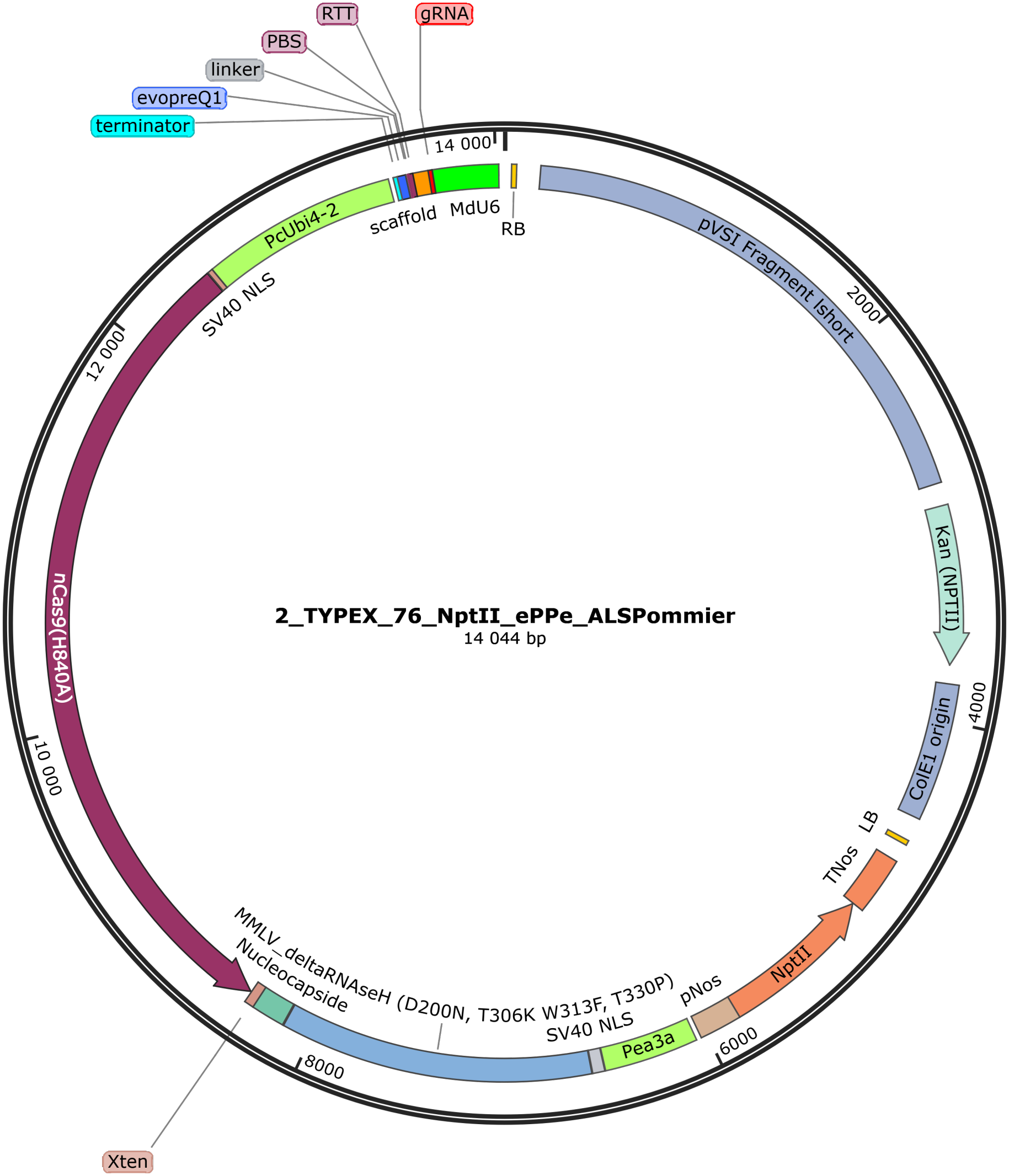
2_TYPEX_76_NptII_ePPe_ALSPommier prime editing plasmid map.

**Figure S6:**
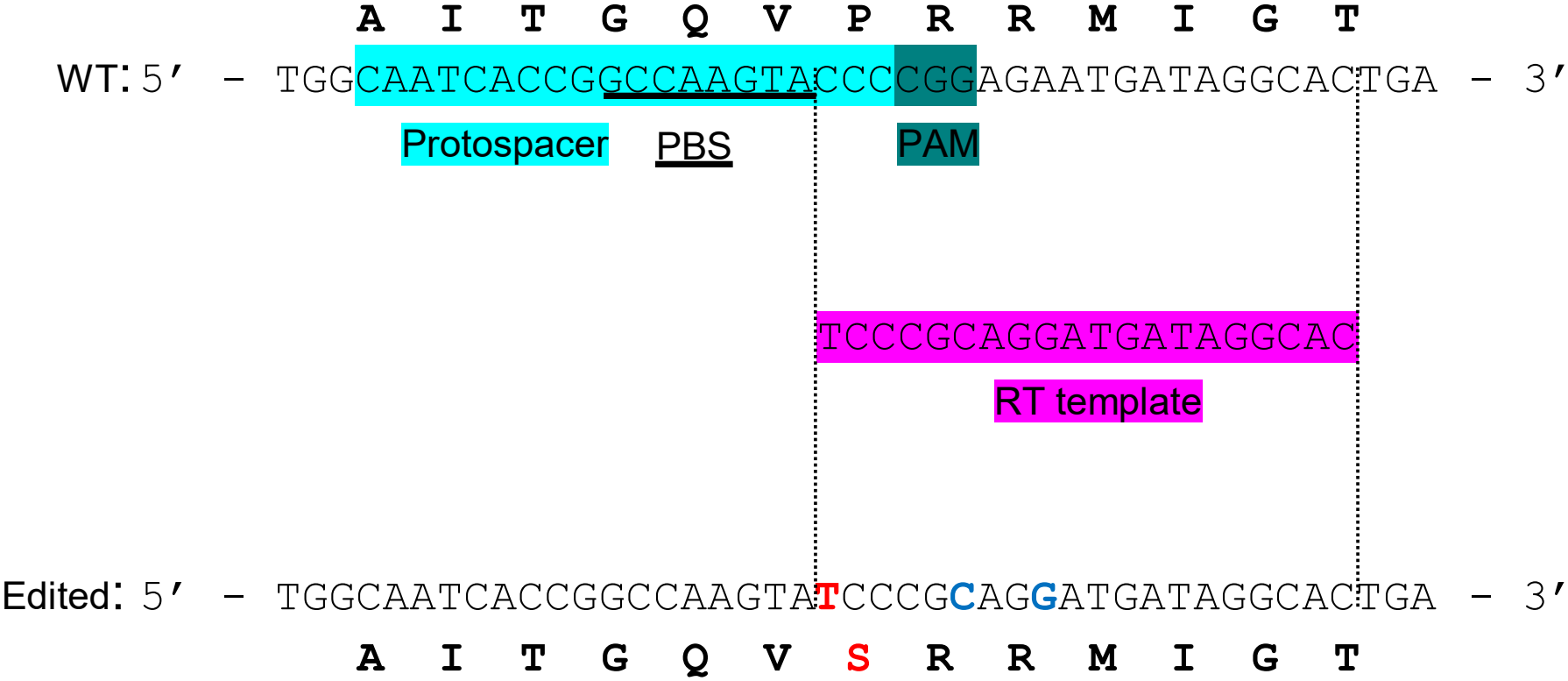
Alignment of the WT and the edited *ALS* alleles. The causal mutation conferring chlorsulfuron resistance is marked in red while the silent mutations are marked in blue.

